# Modular Living Light Building Blocks for Spatially Prescribed Bioluminescence

**DOI:** 10.64898/2026.12.11.773357

**Authors:** Jessica Mckean, Giulia Brachi, Wil V. Srubar

**Affiliations:** Department of Civil, Environmental, and Architectural Engineering, University of Colorado Boulder, Boulder, Colorado 80 309-0428 USA; Materials Science and Engineering Program, 4001 Discovery Drive, University of Colorado 6 Boulder, Boulder, Colorado USA 80303

## Abstract

Bioluminescence provides an optical sense-and-signal platform for engineered living materials (ELMs). Dinoflagellates such as *Pyrocystis lunula* generate flashes in response to mechanical and chemical stimuli. However, fabrication of existing living light materials rely on bulk hydrogel encapsulation, which limits control over cellular distribution and quantitative optical output. Here, we developed a modular strategy for fabricating spatially prescribed living light materials using dinoflagellate-laden hydrogel beads as functional building blocks. Microfluidics enabled single- and multi-cell encapsulation of *P. lunula* in the hydrogel matrix. Systematic control of bead size and cell encapsulation established a quantitative bioluminescence design map spanning a 14-fold range in emission. Bioluminescence was tuned by both the number of encapsulated cells and their relative density, revealing enhanced output beyond cell number alone. Guided by the design map, we assembled living light building blocks into scaled 3-D-printed composite and jammed, perfusable architectures. We demonstrated three levels of programmability, namely (1) tuning output through cellular composition, (2) generating graded optical responses through spatial assembly, and (3) encoding information in prescribed patterns, including bioluminescent Morse Code. These architectures retained functionality over five chemical stimulation cycles across 14 days. This bottom-up approach establishes living-light beads as functional units for engineering living materials with hierarchical control over light emission.

## Introduction

Engineered living materials (ELMs) integrate bioactivity within structured architectures to enable functions such as sensing, actuation, signaling, and environmental responsiveness ^1–3^. These systems have demonstrated potential across diverse applications, from regenerative building materials capable of biomineralization, self-repair, and environmental remediation to biomedical materials designed for biosensing, wound healing, and therapeutic delivery ^4–7^. However, translating biological functions into engineered material architectures requires control over both the spatial organization of microorganisms and the magnitude of their functional output. Although microorganisms have increasingly been incorporated into ELMs, precise control over spatial distribution and magnitude of biological output remains challenging ^3,8^. Addressing these limitations would enable spatially distinct regions within a single material to perform different functions, generate prescribed signaling patterns, or produce graded biological responses.

Among biological functions that can be harnessed within living materials, bioluminescence offers an attractive strategy for self-sustaining optical signaling for potential applications in real-time biosensing, soft robotics, and environmental monitoring ^1–3,9^. Bioluminescent marine dinoflagellates, including *Pyrocystis lunula* (*P. lunula*), are particularly suited to this role because they generate rapid, high-intensity flashes in response to mechanical perturbations in their environment ^10–13^. Thanks to their inherent mechanosensitivity, dinoflagellates recently emerged as sensitive biological reporters of transient mechanical and shear forces in mechanosensing applications ^10–13^. Early biohybrid approaches harnessed this response by incorporating freely suspended dinoflagellate cultures into soft elastomeric devices, enabling mechanical sensing, illumination, and optical signaling through deformation-induced fluid flow ^12^. Subsequent studies incorporated dinoflagellates directly into hydrogel matrices through extrusion and light 3-D printing to generate mechanically responsive living composites with localized cells and defined architectures ^10,11^. These studies established that dinoflagellates can be integrated into engineered materials to couple mechanical inputs with spatially structured optical outputs. However, these approaches primarily exploit the native mechanically induced response, which is intrinsically rapid and transient, occurring on the millisecond timescale ^12,13^, and, therefore, provides limited temporal control over sustained bioluminescent emission.

Our recent work addressed this limitation by introducing chemical stimulation as an alternative mode of activation, extending dinoflagellate bioluminescence beyond transient mechanically induced flashes to sustained and repeatedly activated emission within living hydrogel formulations ^14^. However, existing living light platforms largely rely on bulk materials in which homogenous cellular populations are encapsulated to collectively generate an optical response. Such architectures limit independent control over the biological output and the spatial organization of bioluminescent function after fabrication. More broadly, quantitative design rules linking the fabrication parameters and cellular loading of individual living units to their bioluminescent output remain underdeveloped. Establishing how these unit-level relationships can be leveraged to prescribe spatially resolved bioluminescence across larger living architectures is, therefore, essential for advancing programmable living-light materials with applications in biosensing, optical signaling, soft robotics, and environmental monitoring ^1–3,9^.

Unlike bulk hydrogels that form continuous polymer networks, granular hydrogels consist of discrete hydrogel particles that can be assembled into larger structures while retaining interparticle spaces^15^. Hydrogel microbeads have been incorporated into composite materials to tune rheology, pore architecture, and mass transport ^16–19^. Crosslinked microgels can be combined with secondary hydrogel phases to form composite matrices ^18,20^ or used as sacrificial microporogens to generate defined and interconnected pore networks ^21^. Relatedly, granular living materials leverage hydrogel particles to compartmentalize bacteria, yeast, and algae that are subsequently jammed or assembled by 3-D printing into larger constructs ^15,22–24^.

Building on these foundations, we introduce a modular material design and manufacturing strategy in which individual living light alginate microbeads serve as defined biological units whose cellular composition, bioluminescent output, and spatial organization can be quantitatively programmed. By enabling single-cell encapsulation within discrete microbeads, the platform establishes individual living cells as the fundamental biological units from which functional microbead building blocks can be constructed and spatially organized. High-throughput microfluidic fabrication enables independent control over bead size and cellular loading, producing a range of monodisperse microbeads from 410 to 875 µm in diameter with controlled cellular encapsulation across a 32-fold range, enabling tunable bioluminescent output. Notably, bioluminescent output per cell increased with cell density across bead sizes, indicating that cellular loading influences light emission through both the number of encapsulated cells and their local density. We establish a library of living light building blocks with prescribed outputs spanning a 14-fold intensity range, creating a quantitative design framework in which building blocks can be selected to construct prescribed optical performance. We then translate this bead-level control to larger architectures using granular bioinks for 3-D printing and jamming techniques, drawing on principles from granular hydrogels, packed-bed bioreactors, and granular soft robotics to combine functional modularity with perfusion and spatial organization ^17,19,25^. Informed by the developed design map, we establish three levels of programmable functionality: (1) tuning bioluminescent output through control of individual living units, (2) generating graded optical outputs through their spatial assembly, and (3) encoding information through prescribed spatial patterns of discrete “on” and “off” states, as demonstrated by bioluminescent Morse Code. The resulting constructs retain bioluminescent function following assembly and five cycles of repeated stimulation over 14 days, establishing a bottom-up modular strategy for programming biological function through the fabrication and spatial organization of living units.

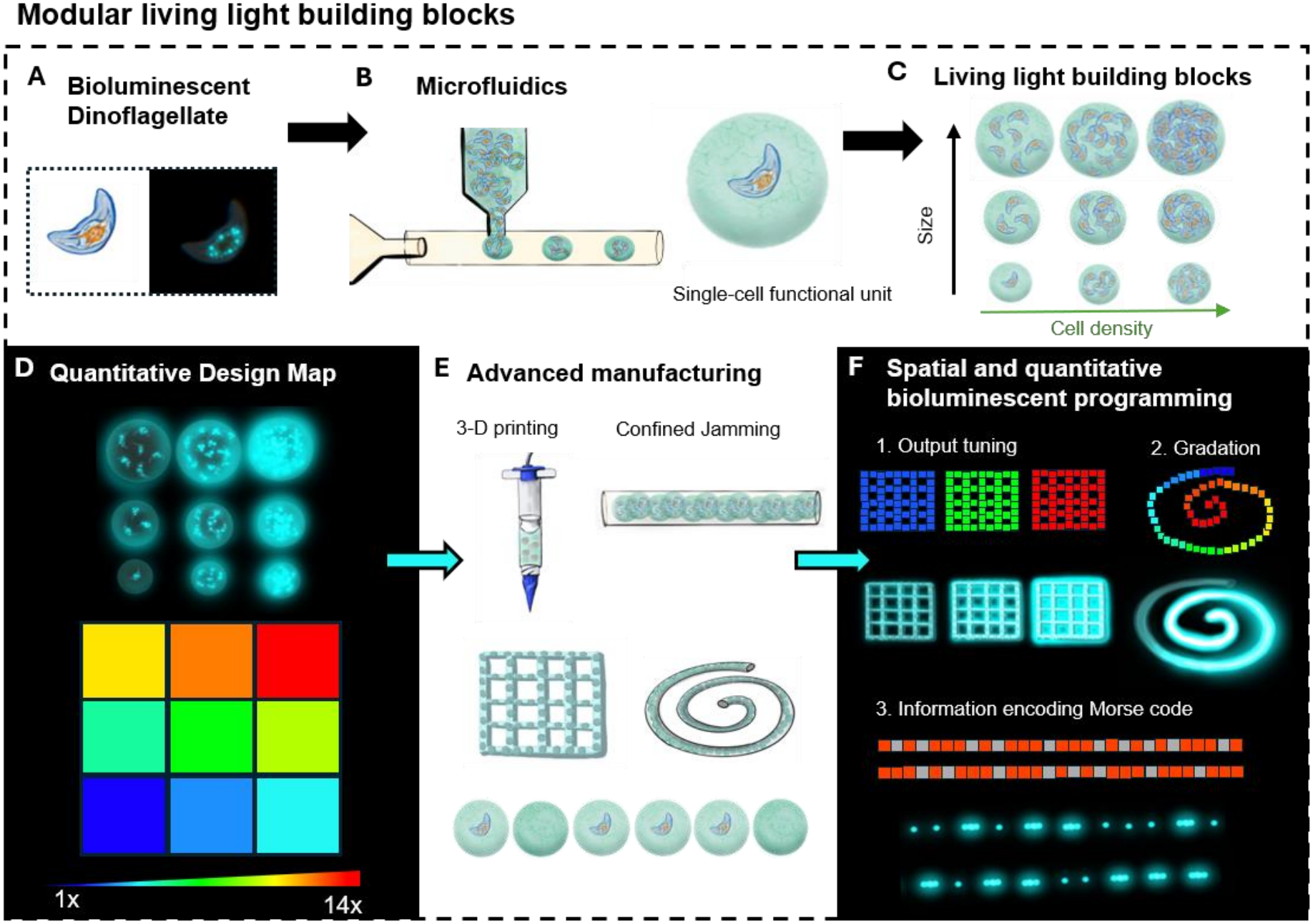

## Results and Discussion

### 1. Microfluidic Fabrication and Optimization of Living Light Microbeads

To generate living light building blocks, a microfluidic technique was used to encapsulate different numbers of cells into different sizes (*i.e.*, small, medium, large) of alginate microbeads (see Fig. 1 A). Emulsion droplet generation was employed to control microbead size, morphology and monodispersity by varying shear and interfacial tension *via* phase flow conditions and surfactant composition ^26–29^.

**Figure 1.**
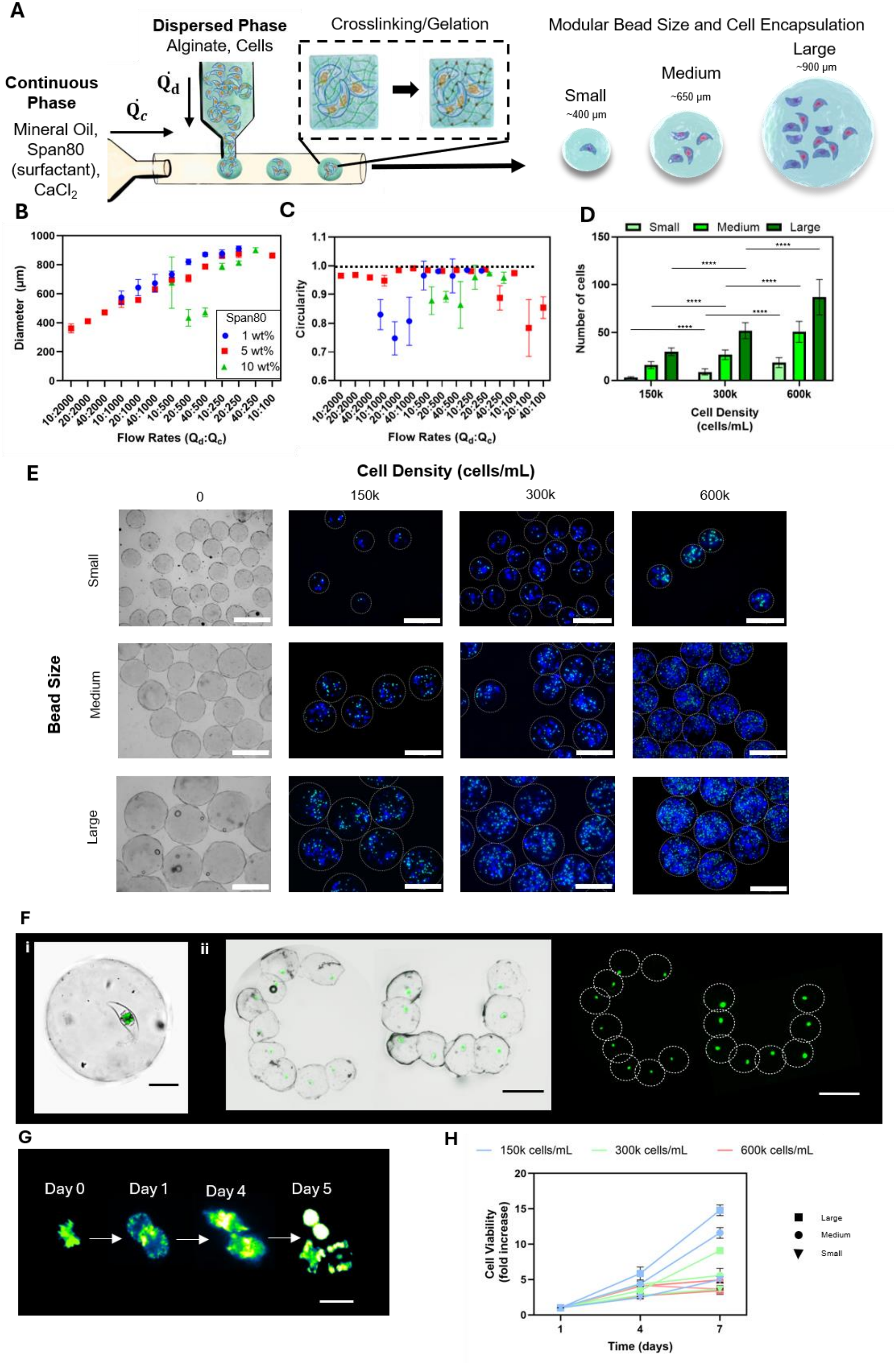
Microfluidic Fabrication and Optimization of Living Light Microbeads. **A)** Schematic of microfluidic bead fabrication. **B)** Bead diameter as a function of dispersed phase (Q_d_), continuous phase (Q_c_) flow rates, and Span80 surfactant concentration (1, 5 and 10 wt%). (N=20) **C)** Circularity of microbeads fabricated under varying flow and surfactant conditions. (N= 10) **D)** Encapsulated cell numbers in small, medium and large beads at initial seeding densities of 150k, 300k, 600k cells/mL. (N=20) (one-way ANOVA, \*\*\*\**P<*0.0001) **E)** Brightfield images of a cellular small, medium and large beads and fluorescence microscopy images of cell-laden beads with varying cell loading. DAPI-stained outer shell is shown in blue and chlorophyll autofluorescence in Cy5 is shown in green. Scale bar, 750 μm. **F) i**, Isolated single cell encapsulated within a small bead. Scale bar, 100 μm. **ii**, Small beads encapsulating single cells arranged on microscope slide in the letter’s “C” and “U” for CU Boulder. Green Cy5 signal displaying autofluorescence of chlorophyll in single cells. Scale bar, 500 μm. **G)** Cy5 fluorescence demonstrating cell proliferation within an alginate bead over 5 days. Scale bar, 50 μm. **H)** MTS metabolic viability assay of cell-laden beads over 7 days across all bead sizes. (N=3).

We varied the dispersed-to-continuous-phase flow rate ratio (Q_d_:Q_c_) and surfactant concentration to tune shear and interfacial forces during droplet formation. Flow rate changes provided modest control over bead size. By increasing Q_d_ or decreasing Q_c_, bead diameter increased by approximately 1.2-1.3-fold, with diameter increases ranging from 88-182 *μm*. This result is consistent with reduced relative shear and prolonged droplet detachment ^28^. Surfactant concentration produced a stronger but more irregular size dependence. Increasing surfactant concentration from 1 to 5 wt% decreased bead diameter by 2-15% with a further 3-40% decrease at 10 wt% under applicable flow conditions. This behavior is consistent with reduced interfacial tension that can promote droplet growth before detachment ^28,29^. Insufficient shear at the lowest values of Q_c_ produced irregular beads, whereas 10 wt% surfactant at these conditions promoted droplet coalescence (Fig. S2 A). These results identify flow rate and surfactant concentration as complementary parameters for controlling bead size while defining a stable fabrication window for spherical bead formation.

Among the conditions tested, 5 wt% surfactant provided the broadest range of stable, highly spherical and monodisperse beads (circularity approaching 1 (Fig. 1C) and coefficient of variation <5%) spanning 410-875 *μm* in diameter (Fig. 1B,C). Thus, we selected 5 wt% surfactant and Q_d_:Q_c_ ratios of 20:2,000, 40:1,000 and 20:250 μL/min for our subsequent experiments. These parameters enabled consistent fabrication of small, medium and large beads with mean diameters of 410, 631, and 875 *μm*, respectively.

To control dinoflagellate loading (*i.e.*, number of cells per bead), small, medium and large cell-laden alginate beads were fabricated using different initial cell densities (*i.e*., 150k, 300k, and 600k cells/mL). At a given bead size, doubling the seeded cell density produced a 2-fold increase in encapsulated cell number (*P*<0.0001), while increasing bead size at a fixed density increased cell loading by 2.7-fold (*P*<0.0001) (Fig. 1D). Importantly, no significant changes in bead diameter were observed following cell encapsulation, suggesting that the addition of cells did not substantially alter viscosity or droplet formation under the conditions tested (Fig. S2 D). The minimal effect of cell incorporation on bead diameter enabled cellular loading to be varied without significantly altering bead diameters, establishing bead size and cellular loading as two independent design parameters. These variables provide a 32-fold range in dinoflagellate encapsulation (3-97 cells per bead), thereby enabling a broad dynamic range for programming bioluminescent output at the individual bead level.

Brightfield and fluorescent microscopy were employed to characterize bead morphology and encapsulated cells (Fig. 1E). Monodisperse and spherical beads with consistent cell encapsulation were observed across all different bead sizes, which indicated a homogenous distribution of cells within the hydrogel matrix (cell walls stained with DAPI and shown in blue). Collectively, these results demonstrate that the microfluidic platform enables reproducible incorporation of spatially distributed living cells across a range of bead architectures, providing a consistent basis for modulating bead function.

To establish the microbeads as functional building blocks at the single-cell level, we fabricated small beads at 150k cells/mL to achieve single-cell encapsulation (Fig. 1Fi). This capability relies on the optimized microfluidic platform’s precise control over droplet generation and resulting bead size combined with controlled cell seeding density to regulate the number of cells encapsulated per bead^26^. Microbeads containing individual cells were subsequently arranged on a microscope slide to form the letters “C” and “U” (Fig. 1Fii), demonstrating that individual cells can be packaged into discrete, spatially addressable living units with each bead and cell serving as a standardized functional building block. These single-cell units provide a foundation for enabling the spatial organization and assembly of living components into larger architectures. They also establish a framework for linking environmental inputs to individual cellular responses and understanding how single-cell behavior contributes to collective population level outcomes.

Cell retention and viability following encapsulation were assessed by fluorescence imaging and quantitative MTS assay (Fig. S3 C) ^30^. Encapsulation within alginate did not prevent cell proliferation. Cell division was observed 4 days post-encapsulation. This finding is consistent with reported proliferation of freely suspended *P. lunula* cells (Fig. 1G) ^30,31^. Cellular proliferation was confirmed by observed increases in chlorophyll autofluorescence (Fig. S3) and metabolic activity over 7 days across all conditions (Fig. 1H). Although all constructs remained viable, lower initial cell densities exhibited greater increases in metabolic activity, consistent with previous observations ^14^. The lower metabolic activities of high cell density constructs are likely due to reduced free space within the hydrogel at these densities, which can limit nutrient and gas exchange overtime and promote cell migration toward the bead periphery ^32^. Since living cells function as the active component of these hybrid materials, maintaining their long-term retention and viability is critical to sustained material functionality.

### 2. Quantitative Bioluminescence Characterization and Design Mapping

We next investigated how control of cell encapsulation within our modular living light beads translates to bioluminescent output. Establishing the relationship between cellular composition and optical performance in the microbeads enables the development of modular building blocks with distinct and predictable light outputs. To investigate this relationship across scales from individual cells within microbeads to bead populations, we quantified the effects of bead size and cell composition on bioluminescent output following acid stimulation using previously established methods for sustained chemical activation of bioluminescence ^14^. At the microscale, brightfield, fluorescence and bioluminescent imaging *via* the N-STORM platform were used to visualize individual encapsulated cells and their corresponding light emission. Quantitative IVIS microscopy was then used to determine how these microscale relationships translate to the optical output of building block populations.

To characterize the bioluminescent response at the microscale and to understand emission dynamics within each bead (*i.e.,* small, medium and large at 150k, 300k or 600k cells/mL, respectively), fluorescence and bioluminescent imaging *via* the N-STORM platform were performed to visualize light output from individual encapsulated cells (Fig. 2A). The Cy5 signal, showing the autofluorescence of chlorophyll within individual cells, was used to identify the spatial distribution of encapsulated cells within each bead with signal density increasing with increasing initial cell density (Fig. 2Aii). Localized bioluminescent signal was then visualized throughout each bead volume following stimulation (Fig. 2Aiii). By multiplexing the Cy5 and bioluminescent signals, we spatially correlated individual light emitting regions within embedded cell locations and generated 2-D binary emission maps (Fig. S4 A). Quantitative assessment revealed that the number of emitting cells increased with both cell density and bead size, as expected. Specifically, significant increases were observed within beads fabricated using 600k cells/mL compared to 300k or 150k cells/mL in small, medium and large beads (*P*<0.05 to *P*<0.0001) (Fig. 2Bi). The positive linear relationship between encapsulated cells and emitting cells numbers demonstrates that control over cell encapsulation translates directly to control over the number of light-emitting cells within each building block.

**Figure 2.**
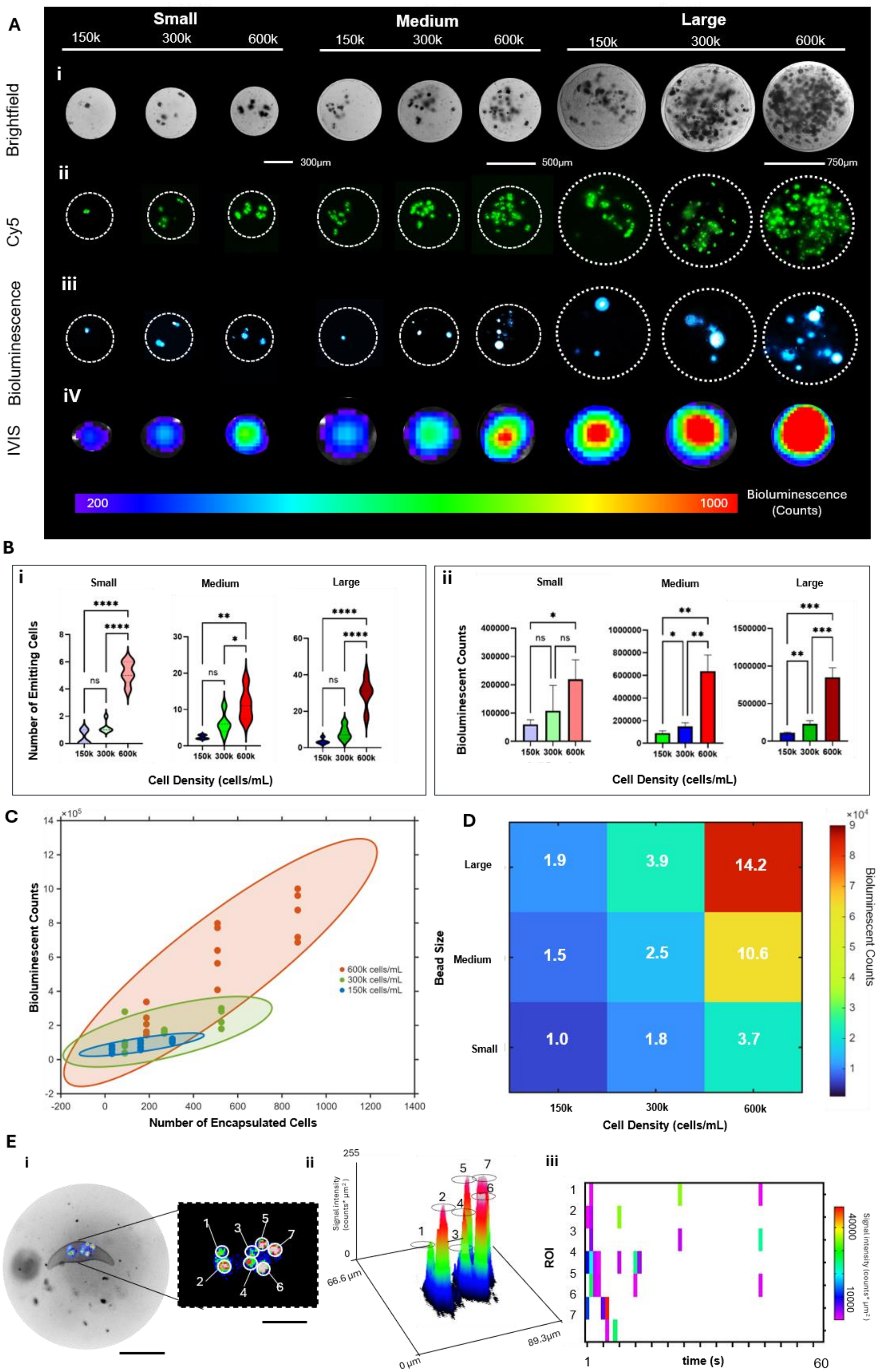
Quantitative Bioluminescence Characterization and Design Mapping. **A) i,** Brightfield, **ii,** Cy5 fluorescent, and **iii,** bioluminescent imaging via N-STORM of each bead type (small, medium, large and 150k, 300k, 600k cells/mL). **iV**, IVIS images and quantification of 10 of each bead type. **B) i,** Number of cells emitting within each bead type quantified from Cy5 and Bioluminescent imaging. (N=5) (one-way ANOVA, ns= non-significant, \**P*<0.05, \*\**P*<0.01, \*\*\**P*<0.001, \*\*\*\**P*<0.0001). **ii,** Integrated bioluminescent counts from 10 of each bead type over 5 minutes via IVIS. (N=5) (One-way ANOVA, ns=non-significant, \**P*<0.05, \*\**P*<0.01, \*\*\**P*<0.001). **C)** IVIS bioluminescent counts correlated to number of encapsulated cells per bead (calculated in Fig. 1). **D)** Bioluminescent counts displayed as fold increase with respect to the small bead at 150k cells/mL in design instructive heat map. **E) i,** Single encapsulated cell in small microbead with superimposed bioluminescent emission captured over 1 minute overlayed on DAPI stained outer shell of cell. Scale bar, 100 µm. Isolated bioluminescent pockets defined as ROI’s. Scale bar, 50 µm. **ii,** Bioluminescent ROI’s displayed as surface emission. **iii**, Temporal emission of bioluminescent ROI’s over 1 minute.

To evaluate how microscale dynamics translate to macroscale, population level behavior, quantitative IVIS microscopy is used to measure output of chemically stimulated wells filled with 10 of each bead type over 5 minutes. Across the nine bead types shown in Fig. 2A (*i.e*., small, medium, and large beads at 150k, 300k, or 600k cells/mL), IVIS measurements revealed increasing photon counts with increasing bead size and initial cell density (*P*<0.05 to *P*<0.001) (Fig. 2Bii). For medium and large beads, significant differences in photon emission were observed across initial seeding densities, with an average 3-fold increase. The lowest emission was observed for small beads seeded at 150k cell/mL whereas large beads seeded at 600k cells/mL exhibited the highest emission, representing a 14-fold increase in bioluminescent counts (6. 0 ∗ 10^4^ ± 1.7 ∗ 10^4^ to 8.5 ∗ 10^5^ ± 1.3 ∗ 10^5^ bioluminescent counts, respectively). These results demonstrate that our modular fabrication approach translates into predictable differences in population-level light output, establishing bead size and cell loading as independent parameters for tuning the optical performance of living light materials.

To further decouple the influence of bead size and seeded cell density on light emission, population level quantitative IVIS results were correlated to the number of encapsulated cells per bead, as seen in Fig. 2C. Interestingly, three distinct linear relationships emerged across the different bead sizes at the three initial seeding densities. Bioluminescent output per cell increased with increasing cell density, suggesting that light output of beads is determined by both the number of cells encapsulated and their local density within the bead volume. This finding indicates that cell loading influences bioluminescent performance beyond simply increasing the number of light emitting cells.

To increase the utility of the light emission results, a bioluminescent intensity map was developed using the quantitative IVIS data (Fig. 2D), providing a quantitative design space in which fabrication parameters can be directly related to optical performance. This approach identifies combinations of bead size and cellular loading that produce defined differences in light production rather than treating bioluminescence as a singular, bulk output. The map enables modular design of light emission across a 14-fold range in intensity.

As demonstrated in Fig. 1F, our fabrication platform offered precision down to single-cell encapsulation. In Fig. 2E, we highlighted how this precise fabrication enabled the characterization of isolated intracellular bioluminescent emission dynamics. The spatial and temporal intensity profiles extracted from bioluminescence imaging showed activation of localized regions of interest (ROIs) within the cell (Fig. 2Ei), which may indicate individual scintillon activity ^33, 31^. The surface plot shown in Fig. 2Eii displayed the superimposed bioluminescent signal intensity over 1 min and showed that each ROI produced a relatively similar cumulative emission. Temporal analysis further highlighted increased co-emission of signal from ROIs within the first 15s. This level of spatial and temporal visualization is particularly valuable for a more mechanistic understanding how individual cells sense and respond to their microenvironment with bioluminescent emission.

### 3. Composite Granular Ink for 3-D Printed, Functionally Graded Living Light Constructs

To translate living light building blocks into larger scale, spatially programmed materials, we developed an additive manufacturing strategy based on composite granular bioinks ^23,24,34^. Building on previous composite biomaterial strategies that incorporate cell laden alginate microbeads within a secondary hydrogel matrix ^20^, we combined cell laden crosslinked alginate microbeads with a secondary alginate phase to form a granular ink (Fig. 3A). In our approach, the microbeads retain their discrete identity of prescribed cellular loading. These individual beads provide prescribed bioluminescent output within the composite ink, enabling individually characterized living units to be assembled into larger architectures without losing bead-level functionality. The resulting bioink was optimized for extrusion-based 3-D printing, enabling spatially defined assembly of the living light microbeads into larger architectures. We then leveraged the bioluminescence design map established in Fig. 2D to prescribe graded light outputs within printed constructs.

**Figure 3.**
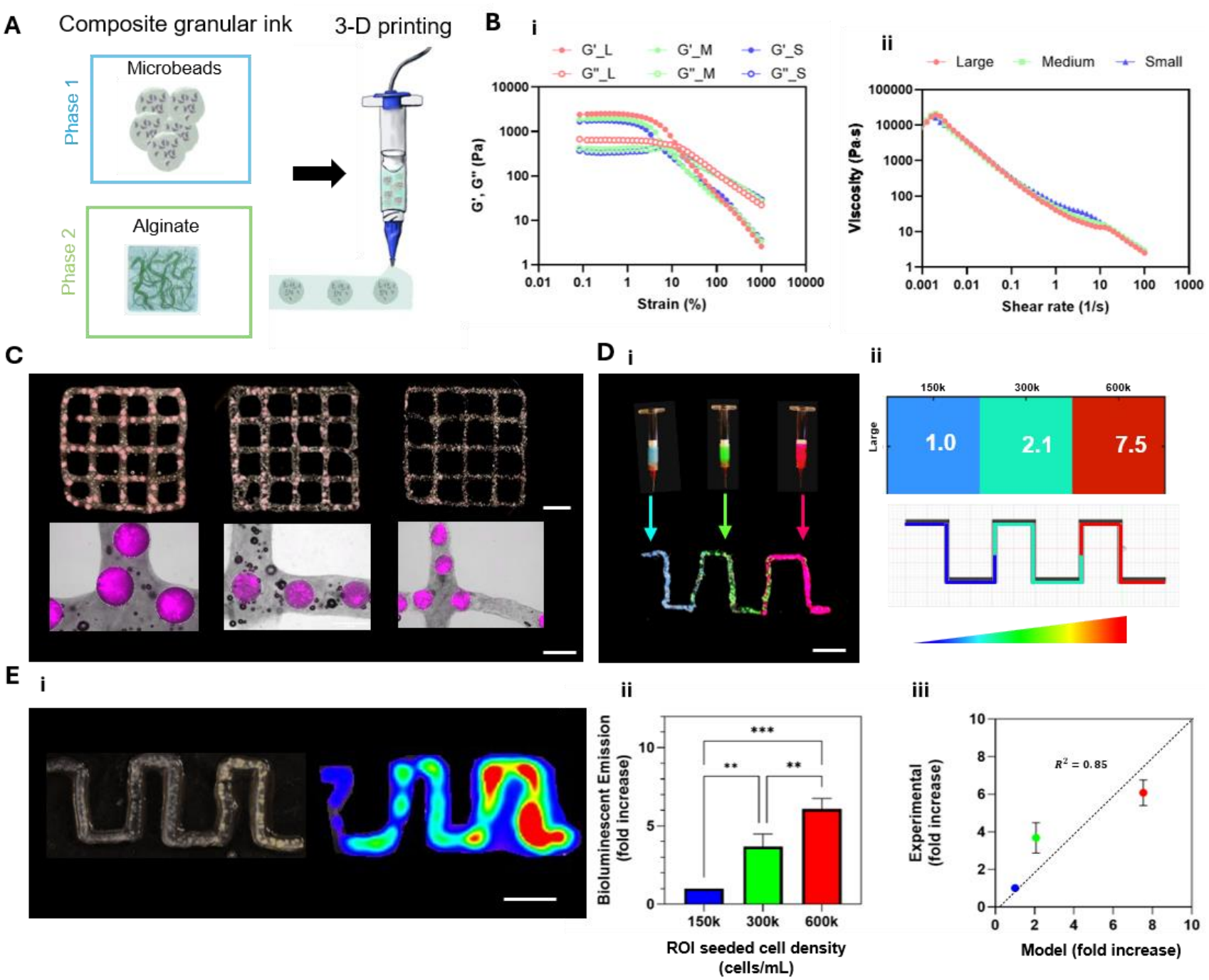
Composite Granular Ink for 3-D Printed Living Light Graded Constructs. **A)** Schematic of composite granular ink composition with fully crosslinked alginate beads as phase 1 and partially crosslinked bulk alginate as phase 2. **B) i,** Strain and **ii**, Viscosity sweep rheology data from composite granular ink with large, medium and small beads. (N=3) **C)** Composite 3-D printed constructs with large, medium and small beads. Scale bar, 10mm. Phase 1 fluorescently tagged, shown in pink in microscope images (Cy5 channel), phase 2 shown in grey brightfield. Scale bar, 750 µm. **D) i,** Multi-ink printing demonstration with inks comprised of different colored phase 1 microbeads. Scale bar, 10mm. **ii**. Predicted functionally graded output of printed material using design map in Fig. 2. **E) i,** Camera image of functionally graded 3-D print with large beads at different seeded cell densities and IVIS image of construct after chemical stimulation displaying graded bioluminescent emission. Scale bar, 10 mm. **ii,** Fold increase of quantitative bioluminescent counts of each ROI with distinct cell density population. (N=3) (one-way ANOVA, \*\**P<*0.01, \*\*\**P<*0.001) **iii,** Comparison of experimentally measured and modeled relative light emission across the graded constructs, showing a linear relationship between predicted and measured values ((*R*^2^ = 0.85). The dashed line represents the line of perfect agreement (y = x).

A composite ink was prepared by mixing equal volumes of fully crosslinked alginate beads with a secondary phase of partially crosslinked alginate to incorporate a high fraction of discrete living units while maintaining a continuous matrix for extrusion (Fig. 3A). To assess printability across bead sizes, the rheological properties of composite granular inks containing large, medium, and small beads were characterized. All formulations exhibited viscoelastic and shear-thinning behavior characteristic of extrusion-printable inks ^34–36^. Strain-sweep measurements (0.1-1000% strain) showed storage moduli (G′) substantially exceeding loss moduli (G″) for all formulations, with an average of G′ and G″ value of 2004 and 483 Pa respectively (Fig. 3Bi). The predominance of G′ indicates an elastic-dominated response conducive to structural stability after extrusion ^34^. Consistent with shear thinning behavior, viscosity decreased substantially with increasing shear rate (0.001-100 s⁻^1^) from average values of 4620 to 2 *Pa* · *s* (Fig. 3Bii). These viscoelastic and shear-thinning properties support extrusion-based 3-D printing across all three bead sizes ^34^.

To optimize 3-D printing across bead sizes, nozzle size, pressure, and printing speed were systematically varied. Large bead inks were most compatible with 16G nozzles while medium and small bead inks were most compatible with 20G nozzles (Fig. S5 A). A pressure of 15 kPa and printing speed of 10 mm/s produced uniform extrusion across all formulations. These optimized conditions yielded high-resolution 3-D printed constructs with spatially defined material phases as shown in Fig. 3C.

Since living light functionality depends directly on metabolically active cells, maintaining cell viability throughout fabrication is critical to material performance. The metabolic activity of cell laden beads was therefore quantified before and after printing *via* MTS assay. Cells in post printed material retained 95 ± 5% of metabolic activity, demonstrating printing conditions to be compatible with cellular activity (Fig. S5 C).

Next, after establishing printability and cell compatibility, we leveraged the spatial resolution of extrusion-based 3-D printing to translate the building block design rules into functionally graded living light materials. Functionally graded bioluminescence provides a route to spatially prescribed light output within a single material. To demonstrate this capability, three distinct composite inks were co-printed within a single construct (Fig. 3 Di). Guided by the bioluminescence design map in Fig. 2D, three inks containing large beads at 150k, 300k, or 600k cells/mL were selected to prescribe predicted bioluminescent outputs along the construct. Using the design map, the resulting architecture was modelled to produce a 1-7.5X fold increase in bioluminescence (Fig. 3 Dii).

The graded construct was printed and subsequently crosslinked in CaCl_2_ before undergoing previously established chemical acid stimulation^14^ and quantitative IVIS imaging (Fig. 3Ei). Bioluminescent photon counts from ROIs corresponding to the 150k, 300k, and 600k cells/mL bead populations display significantly distinct light output with fold increases reported from 1.0, 3.7 and 6.0 (*P*<0.01, *P*<0.001) (Fig. 3Eii). The optical output of the printed material displays highly correlated performance to the modeled material (*R*^2^= 0.85; Fig. 3Eiii). This agreement validates the predictive capability of the bioluminescence design map and demonstrates how modular microbead level control can be translated into macroscale, spatially programmed living light materials with additive manufacturing.

### 4. Confined Jamming for Graded Configurable Architectures

To extend bead-level programmability to larger living architectures, we developed an adaptable assembly strategy using individually functional bioluminescent microbeads as jammed units that would preserve the modularity of each unit, while enabling adaptable material configurations. Unlike 3-D printing, which establishes construct geometry through sequential material deposition, confined granular assembly enables microbeads to be packed into different geometries and potentially rearranged or recovered without requiring reconstruction of the individual units. Leveraging principles from packed bed bioreactors and granular jamming ^17,19,25^ microbeads were packed within silicone tubing to provide structural cohesion while retaining interstitial spaces for fluid transport, offering a versatile approach for constructing living materials suited to applications requiring reconfigurable geometries, including soft robotics and perfusable living systems (Fig. 4A). Modular assembly of the building blocks within this architecture was explored to generate continuous light gradients, with flexible distinct geometries, including spirals and swirls capable of repeated cycles of stimulation.

**Figure 4.**
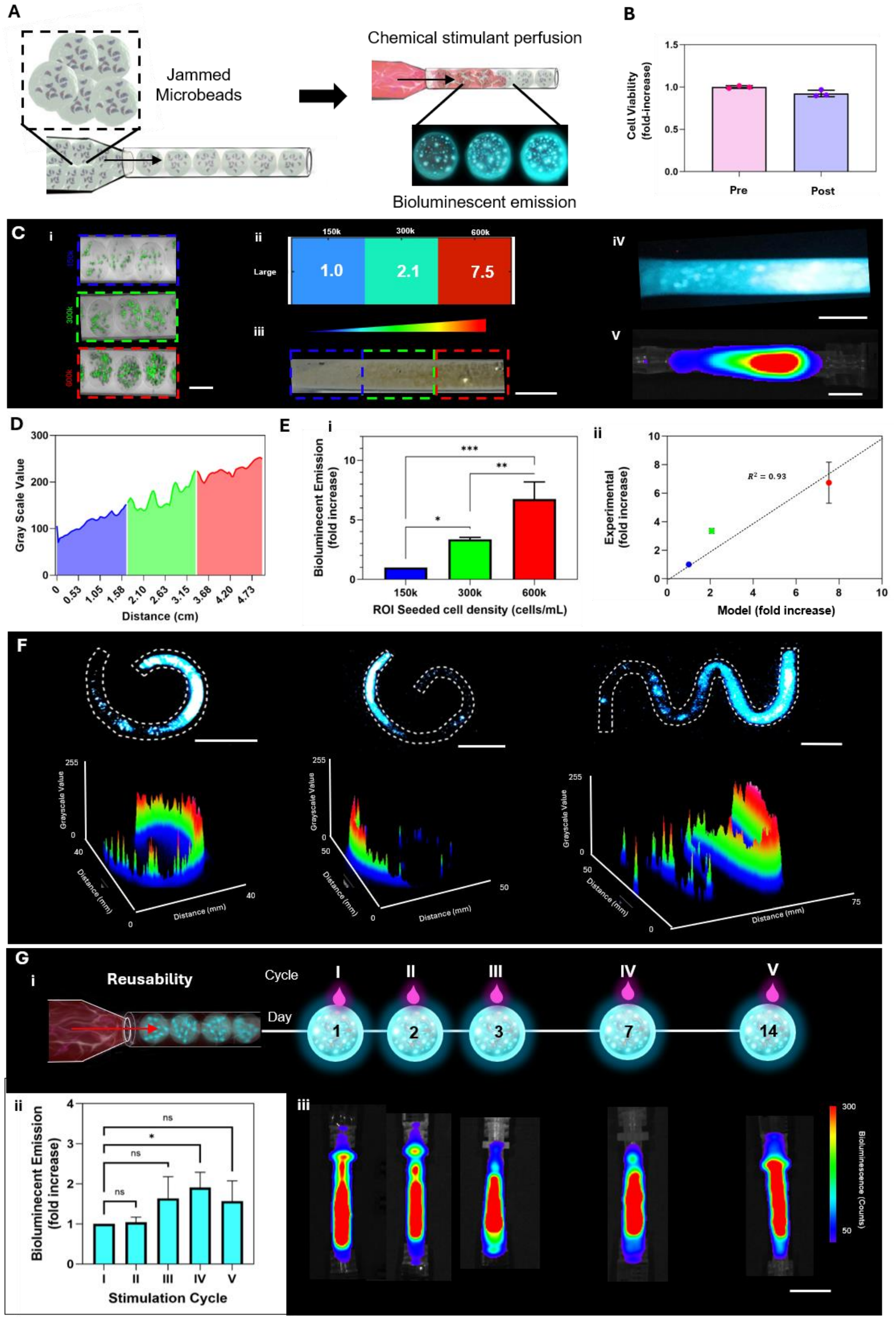
Confined Jamming for Graded Configurable Architectures. **A)** Schematic of microbead jamming into silicon tubing. **B)** MTS metabolic activity before and after jamming of large beads containing 300k cells/mL (N=3). **C) i**, Brightfield and Cy5 images of large beads containing 150k, 300k and 600k cells/mL jammed in 1-mm-ID tubing. Scale bar, 750 µm. **ii**, Predicted emission fold-increase based on the bioluminescent design map in Fig. 2D. **iii**, Graded jammed construct in 3-mm-ID tubing. Scale bar, 10mm. **iv**, Chemically stimulated construct imaged by camera following perfusion. Scale bar, 10 mm. **v**, Corresponding IVIS image of stimulated construct. Scale bar, 10mm. **D)** Grayscale intensity profiles from camera imaging of the stimulated construct. **E) i**, Quantitative IVIS bioluminescence for each cell-density region (N=3)( one-way ANOVA \**P*<0.05, \*\**P*<0.01, \*\*\**P*<0.001). **ii**, Comparison of experimentally measured and modeled relative light emission across the graded constructs, showing a linear relationship between predicted and measured values (*(R*^2^ = 0.93). The dashed line represents the line of perfect agreement (y = x). **F)** Chemically stimulated larger geometric functionally graded jammed constructs and corresponding surface emission plots. Scale bar, 20 mm. **G) i**, Schematic of the reusability study with five stimulation cycles on days 1, 2, 3, 7 and 14. **ii**, IVIS bioluminescent counts at each stimulation cycle, normalized to day 1 (N=3) (one-way ANOVA, ns= non-significant, \**P*<0.05). **iii**, IVIS images following each stimulation cycle. Scale bar, 25 mm.

Jammed alginate beads readily supported liquid transport, with 10-250 *μL*/*min* of liquid easily passing through 50-mm-long constructs using a syringe pump without disrupting bead localization (movie S1). In contrast, bulk alginate constructs packed within silicon tubing did not permit comparable liquid transport, consistent with the increased interconnected porosity of the jammed bead architecture (movie S2) ^17,19,25^.

Since material function relies on active cells, we evaluated the jammed system’s compatibility with long-term functionality with MTS quantitative metabolic assay to assess cell viability on cell laden pre and post jammed beads. Assay results showed cells retain 92 ± 3% of their metabolic activity after jamming, suggesting the method does not negatively impact cell viability (Fig. 4B).

To guide the organization of jammed modular building blocks and predict the optical output of the resulting material, the bioluminescent design map developed in Fig. 2D was used. Jamming large beads containing 150k, 300k, and 600k cells/mL generated a predicted 1-7.5X gradient in light emission along the length of the tube (Fig. 4Ci–iii). Following chemical stimulation, camera and IVIS imaging revealed distinct bioluminescent outputs across the construct ( *P*<0.05, *P*<0.01, *P*<0.001) (Fig. 4Civ,v). Grayscale intensity and IVIS measurements increased with bead seeding density, with the measured outputs closely matching the modeled values ((*R*^2^ = 0.93; Fig. 4D-F). These results demonstrate that granular jamming can translate quantitative optical design rules into spatially programmed living light materials at larger scales. Furthermore, integration with silicon tubing enables perfusion-based stimulation, providing greater control and containment of chemical exposure than bulk submersion while offering a complementary fabrication approach to 3-D printing.

Beyond the advantages of perfusion, the jamming strategy enables reconfigurable spatial organization of the functionally tuned constructs. This capability is relevant to soft robotics and adaptive materials, where spatially tuned and reconfigurable architectures are needed to support distributed sensing and actuation ^25^. Here, functionally distinct microbeads can be rearranged within flexible tubing to generate spatially defined bioluminescent outputs without permanently fixing the material architecture. This flexibility is demonstrated in Fig. 4F, where the organized jamming strategy is implemented using geometrically distinct spiral and swirl configurations. Following perfusion with a chemical stimulant, camera-based image analysis revealed graded bioluminescent output across both the x- and y-directions, demonstrating that the programmed light gradient is preserved despite changes in the overall spatial arrangement of the construct.

To evaluate the suitability of the jamming constructs for reusable operation, we investigated whether their bioluminescent response could be repeatedly elicited over multiple stimulation cycles and maintained over time. The reusability of the jammed constructs was assessed over five stimulation cycles across 14 days. A homogeneous construct composed of large beads containing 300k cells/mL was chemically stimulated, imaged by IVIS for 1 min, flushed with fresh media and returned to the incubator for recovery before the next cycle (days 1, 2, 3, 7 and 14; Fig. 4H). No significant decrease in bioluminescence was observed across cycles relative to the initial emission event, demonstrating sustained functional responsiveness over 14 days. Notably, the constructs recovered to baseline emission after only 1 day, compared with the 7-day recovery previously reported for living light materials ^14^. A significant increase in emission was observed during cycle IV following 3 days of recovery, followed by a return to baseline during cycle V after 6 days of recovery. Together, these results demonstrate the long-term reusability and sustained optical function of the jammed constructs across repeated stimulation events.

Overall, the jammed-tube architecture combined the mass transport advantages of packed-bed bioreactors with the modular spatial organization enabled by granular jamming, while retaining bead-level optical function. To our knowledge, this work provides the first demonstration of a perfusable living light material assembled from individually functional bioluminescent microbeads, enabling spatially programmable optical architectures with repeated stimulation and flexible geometric organization.

### 5. Bioluminescent Spatial Information Encoding: Morse Code

To demonstrate the programming capabilities of the building blocks beyond functional gradation, organized patterning of microbeads into living light Morse Code was explored (Fig.5). This demonstration illustrates how the spatial arrangement of individually functional living units can be used to translate prescribed patterns into recognizable optical signals, extending the platform from graded light generation to spatially encoded information.

**Figure 5.**
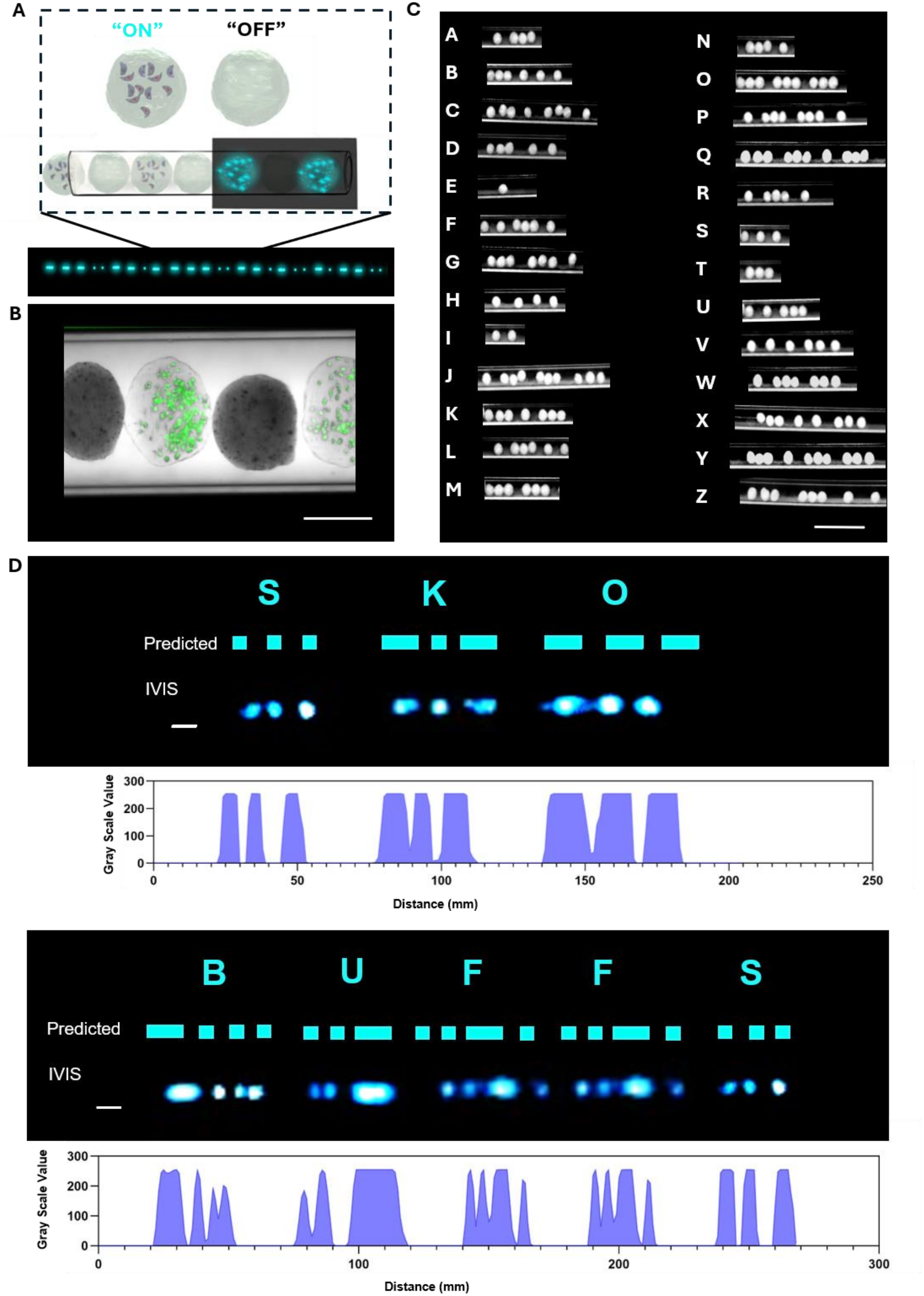
Bioluminescent Spatial Information Encoding: Morse Code. **A)** Schematic of programmable cell-laden “on” and empty “off” beads. **B)** Brightfield and Cy5 fluorescence images of organized jamming of cell-laden and empty large beads within 1-mm-ID silicon tubing. Scale bar, 750 µm. **C)** Organized jamming of fluorescently labeled “on” and empty “off” beads within 1-mm-ID tubing to encode alphabetical Morse code. Scale bar, 5 mm. **D)** Predicted bioluminescent output for the phrase “SKO BUFFS” and corresponding IVIS images of chemically stimulated organized jammed constructs containing cell-laden and empty large alginate beads within 3-mm-ID tubing. Grayscale intensity profiles below the IVIS images depict the experimentally measured bioluminescent Morse code output signal. Scale bar, 15mm. (N=3).

Cell laden and acellular beads were jammed within silicon tubing to generate microscale Morse code patterns using “on” and “off” units (Fig. 5A-C). Different spatial arrangements of these discrete units generated short and long optical signals that were combined to encode individual letters, demonstrating precise, bead level control over optical output. This approach enables individual microbeads to serve as programmable functional units whose composition and spatial position can be prescribed during assembly. This bottom-up strategy is consistent with broader approaches in granular and living materials, where the properties and organization of discrete building blocks can be used to program emergent macroscale behavior ^3,16,17,37–39^.

In Fig. 5 D, the prescribed organization of these individual units is subsequently translated into optical patterning, where cell laden “on” beads and empty “off” beads generate spatially resolved Morse Code “short” or “long” bioluminescent signals following chemical stimulation. By jamming beads to combine these distinct optical patterns, we reproduce the Morse code for the University of Colorado Boulder’s “SKO BUFFS” motto. The resulting IVIS data for each letter produces distinct “short” and “long” signal components with observed output across 5.9 ± 1.2 and 13.6 ± 3.3 mm respectively. In producing significantly distinct optical signal for each Morse component (*P<*0.05), we demonstrate that microscale organization of discrete living units can be directly translated into readable macroscale optical information. This demonstration extends programmable living materials beyond graded light generation to spatially encoded optical signaling, in which the arrangement of bioluminescent building blocks defines discrete “on” and “off” patterns for information encoding. These capabilities establish a modular framework in which the composition, arrangement and number of individual living units can be prescribed to generate defined material-level responses.

## Conclusions

We establish living light microbeads as modular functional building blocks for bottom-up assembly of spatially and functionally tuned ELMs. Microfluidic fabrication enabled precise control over bead size and cellular loading, including single-cell encapsulation, allowing individual living cells to serve as discrete, spatially addressable units. Unlike bulk encapsulated living light materials, in which cellular composition and spatial distribution are difficult to independently prescribe, our approach enables the properties of individual microbeads to be defined before assembly and subsequently organized within larger architectures. By independently tuning bead size and cellular loading, we quantitatively programmed bioluminescent output across a 14-fold range and identified a contribution of local cell density beyond cell number alone. The resulting bioluminescence design map provides a quantitative framework for selecting building blocks with prescribed light outputs prior to assembly. These functional units were subsequently integrated into 3-D printed and jammed perfusable architectures that illustrate three modes of programmable control, including (1) tunable light output, (2) generation of graded optical patterns through discrete spatial assembly, and (3) embedding information through defined sequences of bioluminescent “on” and “off” states using Morse code. The living constructs produced bioluminescent outputs that closely matched design predictions while retaining activity through repeated stimulation over 14 days. This work establishes a platform for programming bioluminescent function within individual building blocks and scaling it to achieve hierarchical control over material-level light emission, providing a foundation for the next generation of living light materials.

## Materials and Methods

### Materials

*Pyrocystis lunula* (*P. lunula*) (strain CCMP731) was purchased from the Bigelow National Center for Marine Algae and Microbiota (East Boothbay, ME, USA). Materials for the culturing media include sea salt (ASTM D1141-98) obtained from Lake Products Company LLC (Florissant, MO, USA), nickel sulfate (NiSO₄), sodium nitrate (NaNO₃), sodium dihydrogen phosphate (NaH₂PO₄), and potassium chromate (K₂CrO₄) and were obtained from Thermo Fisher Scientific (Waltham, MA, USA). Sterile 0.22 μm membrane filters (1 L capacity) were from Corning (Tewksbury, MA, USA). CellTiter 96® Aqueous One Solution Cell Proliferation Assay MTS (3-(4,5-dimethylthiazol-2-yl)-5-(3-carboxymethoxyphenyl)-2-(4-sulfophenyl)-2H-tetrazolium) from Promega was used to assess cell viability.

Sodium alginate, 4′,6-diamidino-2-phenylindole dihydrochloride (DAPI), and Span 80 were obtained from Sigma-Aldrich (Burlington, MA, USA). Low density mineral oil (0.833 g/mL) was purchased from Thermo Fisher Scientific (Waltham, MA, USA). Calcium chloride (CaCl₂) was purchased from Carolina Biological Supply (Burlington, NC, USA). Cell counts were performed using a 4-chip disposable hemocytometer (Neubauer Improved; Bulldog Bio). Cell culture wells (6-well and 96-well plates) and flasks (250 mL) were from Thermo Fisher Scientific. Microscopy images were acquired using μ-Dish 35 mm high, uncoated, glass-bottom dishes (ibidi, Germany). To fabricate the microfluidic device (1 mm, inner diameter ( ID); 3mm, outer diameter (OD)) silicone tubing and luer to hosebarb connectors, and 400 *μm* nylon plastic mesh filter were purchased from McMaster-Carr. 27 G (0.21 mm ID; 0.42 OD) blunt needles from Benecreate and KD Scientific dual infusion syringe pump were used. Sterile polystyrene six-well tissue culture plates were obtained from CellTreat Scientific Products, 50-mL polypropylene conical centrifuge tubes were obtained from Corning, and sterile, transparent polystyrene Petri dishes (92 mm diameter × 16 mm height) were obtained from SARSTEDT (Germany). Standardized pH 4 buffer solution was obtained from Biopharm Laboratories (Bluffdale, UT, USA). All solvents were of analytical grade.

## Methods

### Microfluidic device design

The microfluidic device consisted of a dual immersion syringe pump fitted with 3 mL and 10 mL disposable syringes corresponding to the disperse and continuous phase, respectively. The continuous phase syringe was connected to a 100 cm length silicone tubing (1mm ID; 3mm OD) *via* a luer lock connector. A 27 G port was created 15 cm downstream from the tubing inlet and fitted with a custom 3-D printed T-junction connector. A 27 G blunt needle was attached to the dispersed-phase syringe, passed through the custom T-junction connector, and inserted into the opening in the silicone tubing (sx)

### Microbead fabrication and characterization

Device operating conditions were systematically varied to control microbead morphology and size. The dispersed phase comprised of 4wt% sodium alginate, while the continuous phase consisted of low density mineral oil, 6.2 wt% CaCl₂ and Span 80 surfactant (1, 5, or 10 wt%). The flow rate of the dispersed phase was varied from 10-40 μL/min (10, 20 and 40 *μL*/min), while the continuous phase was varied from 100-2000 μL/min (100, 250, 500, 1000 and 2000 *μL*/*min*). Microbeads were collected in a1wt% CaCl₂ bath, and allowed to crosslink for 10 minutes to complete gelation. Beads were harvested from the aqueous phase of the collection bath, and washed 3x with 1wt% CaCl₂ solution to remove any residual oil or surfactant.

To evaluate microbead size and morphology, harvested alginate microbeads were imaged at 4× magnification in brightfield mode using an EVOS F5000 fluorescence microscope. For each bead formulation, 20 individual microbeads were imaged and analyzed for diameter using ImageJ Fiji software.

### Pyrocystis lunula culturing

Culturing of *P. lunula* was done in L1 media comprised of 41.95 g/L ocean salts with trace metals and vitamins, according to Guillard’s formulation^40^. Media was sterilized via 0.22 µm filtration. Cultures were grown in sterile cell culture flasks under a 12 h light/12 h dark inverted circadian cycle (cool white LED illumination) at 24°C. Following previously established protocols, cultures were passaged every three weeks with a 1:3 dilution to ensure exponential growth^14^.

### Living light microbead fabrication and characterization

For cell-laden constructs, *P. lunula* cells were harvested during their dark phase and centrifuged at 1,500 rpm for 10 min. The resulting pellet was then resuspended in 1 mL of L1 media, cells were counted using a hemocytometer and gently mixed into the alginate precursor to the desired cell density (*i.e.*, 150k, 300k, 600k cells/mL). The cell-laden alginate solution served as the dispersed phase for microfluidic encapsulation following the same protocol used for acellular beads. Living beads were washed with L1 media to remove residual oil and surfactant to ensure cellular viability, and cultured in 6-well plates with sterile L1 media under standard growth conditions.

To evaluate cell encapsulation, microbeads were imaged using brightfield and fluorescence microscopy. Cell walls were stained with DAPI and imaged using the DAPI channel, while Cy5 fluorescence was used to visualize cellular autofluorescence. For each bead formulation, 20 individual microbeads were imaged using the Cy5 fluorescence channel, and the number of encapsulated cells per bead was quantified using Fiji (ImageJ). Individual cells were identified by thresholding the Cy5 fluorescence signal, followed by particle analysis using the Analyze Particles function.

Cell viability was assessed over 7 days *via* qualitative monitoring of chlorophyll autofluorescence (Cy5 channel) using an EVOS F5000 fluorescence microscope, and by quantitative MTS colorimetric assay (CellTiter 96®, Promega). For MTS analysis, 10 large, 25 medium and 50 small beads encapsulating either 150k, 300k, 600k cells/mL were incubated with 20 µL MTS reagent and 100 µL of L1 media for 3 h at 24 °C. Absorbance was then quantified at 490 nm using a multi-well plate reader (Tecan Spark reader).

### Composite granular ink formulation for extrusion bioprinting

Composite granular inks were formulated by mixing fully crosslinked alginate microbeads with a partially-crosslinked alginate solution (1:4 volume 1 wt% *CaCl*_2_: 4wt% alginate) at a 1:2 volumetric ratio.

Rheological properties were characterized using an Anton Paar MCR 702e rheometer equipped with a 20 mm aluminum plate (gap: 1.0 mm). Shear rate sweep (0.01–1000% strain at 1 Hz) and viscosity measurements (0.001 to 100 s⁻¹) were performed at 24 °C to determine viscoelastic moduli (G′, G″) and shear-thinning behavior.

To fabricate composite living light materials, cell-laden inks were loaded into sterile 3 mL cartridges and extruded using a BIO X extrusion-based bioprinter (Cellink) at room temperature. Conical nozzles ranging from 14G-22G were evaluated to optimize shape fidelity and printing resolution with different bead sizes.

Composite constructs were printed onto plastic petri dishes subsequently crosslinked by immersion in 1 wt% CaCl₂ for 10 min. Following crosslinking, constructs were rinsed with sterile L1 media and incubated in fresh sterile L1 at 24 °C under standard culture conditions until further analysis.

Functionally graded 3D prints were fabricated by using three different composite inks encapsulating large beads at either 150k, 300k, 600k cells/mL. Equal lengths of each ink formulation were sequentially printed to generate spatially controlled gradients in cell density, followed by post-crosslinking and rinsing as previously described.

### Confined jamming of granular living beads

A platform for manufacturing jammed granular living-light materials was developed by packing dinoflagellate-embedding beads into silicone tubing. Silicone tubing of either 1 mm ID or 3mm ID was cut to desired length and capped at one end with a hose bard fitted with 400 *μL* mesh filter. Microbeads were introduced into the open end of the tubing using a 3 mL syringe fitted with a 16G conical dispensing tip until the desired packing length was achieved.

Functionally graded jammed constructs were fabricated by packing equal lengths of 150k, 300k and 600k cells/mL large beads into the 3 mm ID tubing.

To evaluate reusability, constructs were jammed into 3 mm ID silicon tubing using large beads encapsulating 300k cells/mL. The constructs were chemically stimulated with a pH 4 buffer solution over five cycles on days 1, 2, 3, 7, and 14 ^14^. Following each stimulation, the constructs were washed with 5 mL of L1 medium and returned to standard culture conditions within the tubing for recovery between cycles.

To spatially encode information using Morse code, cell-laden (“on”) and acellular (“off”) microbeads were individually pipetted into silicone tubing in a predefined sequence to form spatially organized patterns. For the optical demonstration of “SKO BUFFS,” each unit consisted of 10 microbeads. A short signal was represented by one “on” unit, whereas a long signal was represented by three consecutive “on” units. Individual signals were separated by one “off” unit.

### High-resolution bioluminescence imaging of chemically stimulated cell-laden microbeads

To resolve bioluminescent dynamics at the single-cell level within individual microbeads, high-resolution imaging was performed using a Nikon N-STORM super-resolution system equipped with a Hamamatsu ORCA-Quest qCMOS camera in bioluminescence mode (no illumination, 1 s exposure per frame). Briefly, beads were transferred to a μ-Dish and chemical stimulation was delivered by gently adding 1mL of pH4 buffer solution. Following stimulation, bioluminescence was recorded through the acquisition of 2 consecutive z-stacks collected at 4X with a 10 *μm* step size over a total imaging depth of 400 *μm*. Z-stacks of the chlorophyl autofluorescence (Cy5 channel; Ex/Em: 640/670 nm) with an exposure time of 4 ms and 5 *μm* steps over the range of 400 *μm* was also acquired, followed by a brightfield image of the same microbead to provide structural context and correlate cell distribution and bioluminescence emission.

For characterization of the bioluminescent signal, images were processed and quantified using Fiji (ImageJ). Regions of interest (ROIs) corresponding to individual cells were identified by thresholding the Cy5 fluorescence signal, followed by particle analysis using the Analyze Particles function. Bioluminescence intensity was then quantified within the corresponding ROIs to estimate light emission associated with individual cells.

### IVIS-Based Macroscale Quantitative Bioluminescence Imaging

To quantitatively assess the macroscale bioluminescent output of each bead type, bioluminescence was quantified using an IVIS Lumina imaging system (PerkinElmer). Ten microbeads of each type were pipetted into a black 96 well plate, followed by addition of pH 4 buffer solution. IVIS imaging was then performed over 5 minutes, acquiring images every 12s and with an exposure time of 2 s. Total photon flux was quantified at each time point (N = 5). Regions of interest (ROIs) were defined around individual wells by using the IVIS Lumina Software system (PerkinElmer), and total photon counts/well per timepoint were extracted for further analysis.

Quantitative bioluminescence of the functionally graded 3-D prints was also characterized with the IVIS imaging. Constructs were imaged individually and placed onto a petri dish before removing any residual L1 media. A pH 4 buffer solution was gently added until samples were fully submerged. Imaging was then performed over a 5-minute window post-stimulation, following the acquisition settings described above (N = 3). For image analysis, 3 ROIs corresponding to the distinct bead populations were defined along the length of the printed construct.

Functionally graded jammed constructs were also assessed using an IVIS Lumina system. A 3 mL syringe was used to purge any L1 media within the construct and a new syringe filled with pH 4 buffer was attached to the construct. 3mL of stimulant was perfused through and constructs were immediately transferred to the IVIS chamber and imaged over a 5-minute window using the image settings described above (N = 3). For image analysis of the functionally graded constructs, 3 ROIs corresponding to the distinct bead type populations were defined along the length of the tube. For reusability studies, a single ROI encompassing the entire construct was defined for processing.

Following the same protocol for jammed constructs, Morse code demonstration constructs were stimulated and imaged using the IVIS Lumina system over a 2-min acquisition period. A representative image was converted to a binary image, and the spatial distribution of bioluminescence along the length of the construct was quantified in Fiji (ImageJ) by extracting pixel intensity values along a line spanning the construct.

### Macroscale video imaging of living-light constructs

Macroscopic bioluminescence of jammed tube and 3-D printed constructs was recorded using a Canon EOS 90D DSLR camera (f/1.4, ISO 12,800, 30 fps) in a dark chamber following previously established protocols ^14^.

For functionally graded jammed constructs, tubing was configured into the desired shape using a custom pegged platform and chemically stimulated with a pH 4 buffer solution as described above. Bioluminescence was recorded for 3 minutes following chemical stimulation. Individual video frames were extracted for image analysis and converted to binary images to identify regions of interest. Grayscale intensity values in representative frames were then quantified using Fiji (ImageJ) to characterize the spatial distribution of bioluminescence.

## Statistical Analysis

All data are presented as mean ± standard deviation (SD), unless otherwise stated. Statistical significance was assessed using Welch’s *t*-test for comparisons between two groups and one-way ANOVA for comparisons among multiple groups, as appropriate. Statistical significance was defined as *P* < 0.05. All statistical analyses and data visualizations were performed using GraphPad Prism (version 11.1.0) and MATLAB (R2025a).

## Acknowledgments

The authors gratefully acknowledge M. H. Fyfe for their support, guidance, and contributions to maintaining laboratory operations throughout this project. The imaging work was performed at the BioFrontiers Institute’s Advanced Light Microscopy Core (RRID: SCR_018302). The Nikon Ti2-E N-STORM microscope is supported by the Howard Hughes Medical Institute.

## References

1. Liu, S. & Xu, W. Engineered Living Materials-Based Sensing and Actuation. Front. Sens. 1, (2020).

2. Appiah, C. et al. Living Materials Herald a New Era in Soft Robotics. Adv. Mater. 31, 1807747 (2019).

3. Gilbert, C. et al. Living materials with programmable functionalities grown from engineered microbial co-cultures. Nat. Mater. 20, 691–700 (2021).

4. Rodrigo-Navarro, A., Sankaran, S., Dalby, M. J., del Campo, A. & Salmeron-Sanchez, M. Engineered living biomaterials. Nat. Rev. Mater. 6, 1175–1190 (2021).

5. McBee, R. M. et al. Engineering living and regenerative fungal–bacterial biocomposite structures. Nat. Mater. 21, 471–478 (2022).

6. Heveran, C. M. et al. Biomineralization and Successive Regeneration of Engineered Living Building Materials. Matter 2, 481–494 (2020).

7. An, B. et al. Engineered Living Materials For Sustainability. Chem. Rev. 123, 2349–2419 (2023).

8. Cao, Y. et al. Programmable assembly of pressure sensors using pattern-forming bacteria. Nat. Biotechnol. 35, 1087–1093 (2017).

9. Duraj-Thatte, A. M. et al. Genetically Programmable Self-Regenerating Bacterial Hydrogels. Adv. Mater. 31, 1901826 (2019).

10. Li, C. et al. Ultrasensitive and robust mechanoluminescent living composites. Sci. Adv. 9, eadi8643 (2023).

11. Boons, R. et al. Light-based 3D printing of mechanoluminescent living gels loaded with dinoflagellates. Sci. Adv. 12, eadz0017 (2026).

12. Li, C. et al. Highly robust and soft biohybrid mechanoluminescence for optical signaling and illumination. Nat. Commun. 13, 3914 (2022).

13. Tesson, B. & Latz, M. I. Mechanosensitivity of a Rapid Bioluminescence Reporter System Assessed by Atomic Force Microscopy. Biophys. J. 108, 1341–1351 (2015).

14. Brachi, G., McKean, J., Lee, C. P., Edwin-Ezeh, J. & Srubar, W. V. Chemical stimulation sustains bioluminescence of living light materials. Sci. Adv. 12, eaee3907 (2026).

15. Adelani, S. O., Riffe, M. B., Burdick, J. A. & Bay, R. K. Granular hydrogel composites as matrices for engineered living materials. ACS Appl. Polym. Mater. 8, 18000–18009 (2026).

16. Emiroglu, D. B. et al. Building block properties govern granular hydrogel mechanics through contact deformations. Sci. Adv. 8, eadd8570 (2022).

17. Riley, L., Schirmer, L. & Segura, T. Granular hydrogels: emergent properties of jammed hydrogel microparticles and their applications in tissue repair and regeneration. Curr. Opin. Biotechnol. 60, 1–8 (2019).

18. Muir, V. G. et al. Influence of Microgel and Interstitial Matrix Compositions on Granular Hydrogel Composite Properties. Adv. Sci. 10, 2206117 (2023).

19. Moon, D., Song, K. H. & Doh, J. Jammed microgels fabricated via various methods for biological studies. Korean J. Chem. Eng. 40, 267–275 (2023).

20. Panebianco, C. J. et al. Genipin-crosslinked fibrin seeded with oxidized alginate microbeads as a novel composite biomaterial strategy for intervertebral disc cell therapy. Biomaterials 287, 121641 (2022).

21. Caires, H. R. et al. Advancing organ-on-chip models with a sacrificial granular hydrogel strategy for enhanced permeability and biomimicry. Small Methods 9, e00652 (2025).

22. Tran, D. T. et al. Growth Dynamics of Microalgae Encapsulated in Hydrogel Micro Beads. Nano Sel. 6, e70023 (2025).

23. Ou, Y. et al. Bioprinting microporous functional living materials from protein-based core-shell microgels. Nat. Commun. 14, 322 (2023).

24. Li, Y. et al. Biocatalytic living materials built by compartmentalized microorganisms in annealable granular hydrogels. Chem. Eng. J. 445, 136822 (2022).

25. Hrehova, S., Hošovský, A., Husár, J. & Krenický, T. Granular Jamming in Soft Robotics: Simulation Frameworks and Emerging Possibilities—Review. Biomimetics 11, 193 (2026).

26. Tran, D. T. et al. Microfluidic Generation of Calcium Alginate Hydrogel Beads using External Gelation for Microalgae Cultivation. ChemNanoMat 11, e202400549 (2025).

27. Vijayan, S. & Hashimoto, M. 3D printed fittings and fluidic modules for customizable droplet generators. RSC Adv. 9, 2822–2828 (2019).

28. Li, Y., Huang, D., Zhang, Y., Xiao, Y. & Zhang, X. Microfluidic-assisted engineering of hydrogels with microscale complexity. Acta Biomater. 199, 1–17 (2025).

29. Oveysi, M., Zaker, M. A., Peregrino, G., Bazargan, V. & Marengo, M. Droplet-based fabrication of alginate hydrogel microparticles in presence of surfactants. Microffuid. Nanoffuidics 27, 45 (2023).

30. Swift, E. & Meunier, V. Effects of Light Intensity on Division Rate, Stimulable Bioluminescence and Cell Size of the Oceanic Dinoflagellates Dissodinium Lunula, Pyrocystis Fusiformis and P. Noctiluca. J. Phycol. 12, 14–22 (1976).

31. Seo, K. S. & Fritz, L. Cell ultrastructural changes correlate with circadian rhythms in *Pyrocystis lunula* (Pyrrophyta). J. Phycol. 36, 351–358 (2000).

32. Gross, J. D., Constantinidis, I. & Sambanis, A. Modeling of encapsulated cell systems. J. Theor. Biol. 244, 500–510 (2007).

33. Schramma, N., Casas Canales, G. & Jalaal, M. Light-regulated chloroplast morphodynamics in a single-celled dinoflagellate. Proc. Natl. Acad. Sci. U.S.A. 121, e2411725121 (2024).

34. Thareja, P., Swarupa, S., Ahmad, S. & Jinugu, M. E. Hydrogel-based inks for extrusion 3D printing: A rheological viewpoint. Curr. Opin. Colloid Interface Sci. 77, 101918 (2025).

35. An, C. et al. The microparticulate inks for bioprinting applications. Mater. Today Bio 24, 100930 (2024).

36. Qazi, T. H., Muir, V. G. & Burdick, J. A. Methods to Characterize Granular Hydrogel Rheological Properties, Porosity, and Cell Invasion. ACS Biomater. Sci. Eng. 8, 1427–1442 (2022).

37. Fica, A. et al. Jammed interconnected bilayer emulsions as 3D-printable biological tissue mimics. Nat. Mater. 25, 1623–1633 (2026).

41. Hong, S. Interfacial assembly of microgels: From granular hydrogels to programmable materials. Small Struct. 7, e70529 (2026).

39. Walker, K. T. et al. Self-pigmenting textiles grown from cellulose-producing bacteria with engineered tyrosinase expression. Nat. Biotechnol. 43, 345–354 (2025).

40. Guillard, R. R. L. & Hargraves, P. E. Stichochrysis immobilis is a diatom, not a chrysophyte. Phycologia 32, 234–236 (1993).

