## Supplementary File for "Modular Living Light Building Blocks for Spatially Prescribed Bioluminescence"

[†] Corresponding authors. Email: giulia.brachi@colorado.edu, wsrubar@colorado.edu

#### S1. Microfluidic device

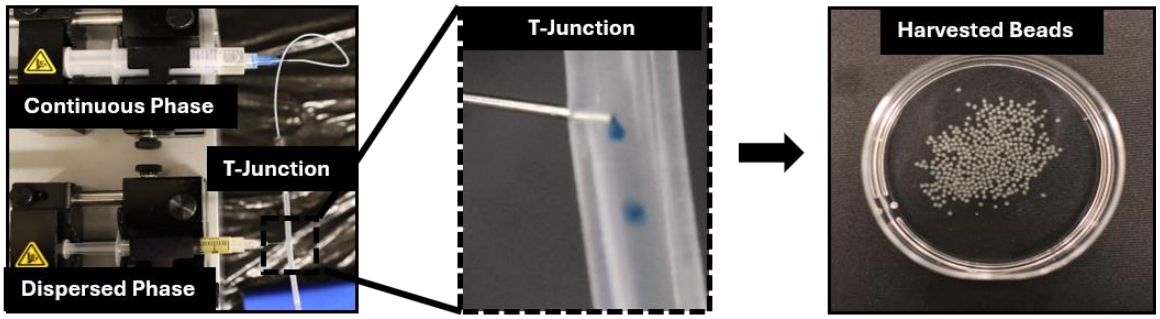


**Figure S1**. Microfluidic device comprised of a syringe pump and a blunt needle attached to the dispersed phase syringe forming a T-junction. A close up of the T-junction shows droplet formation of blue dyed alginate into the oil continuous phase. Harvested large beads are shown collected in a petri dish.

### S2. Microfluidic bead optimization

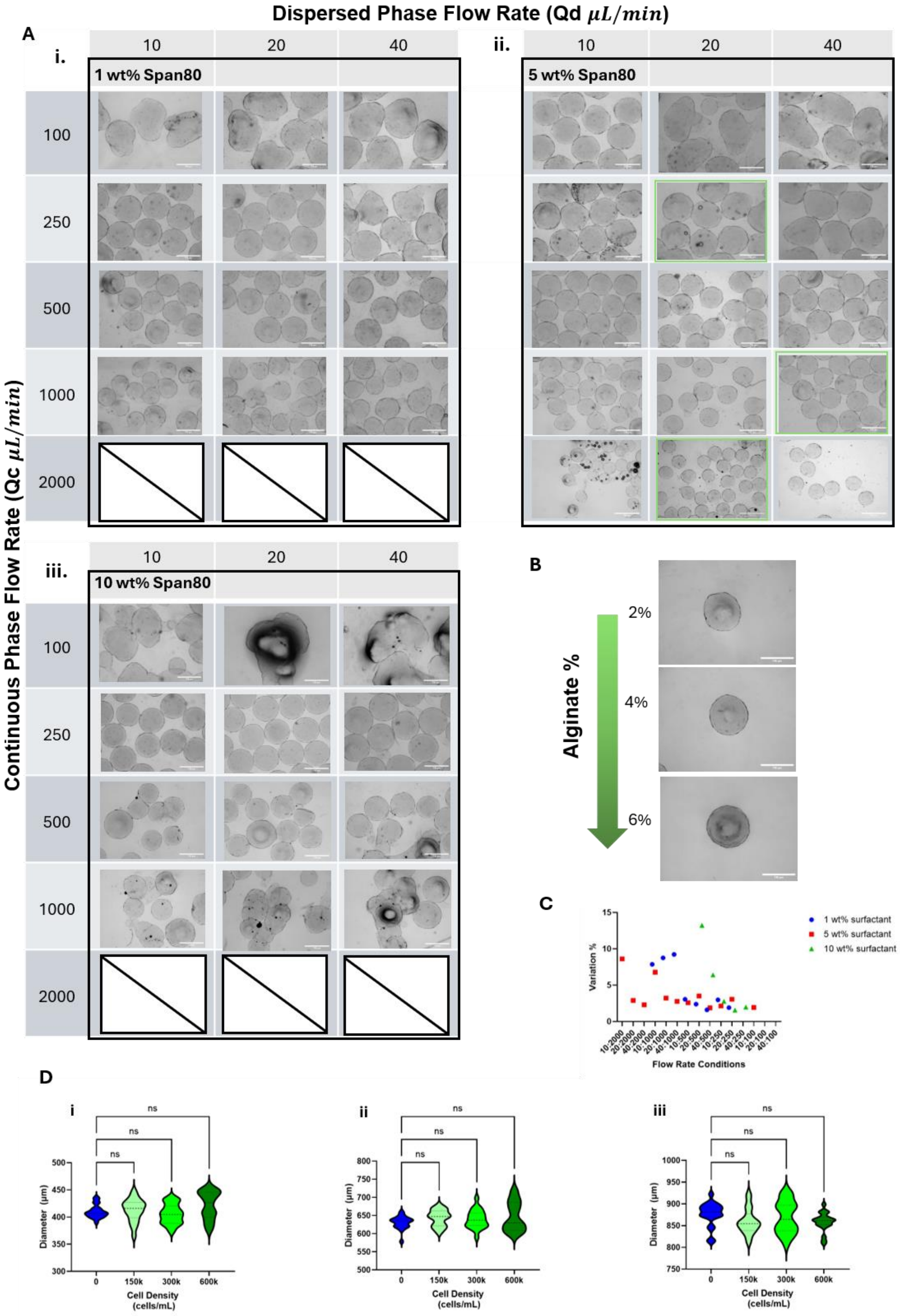



**Figure S2. A)** Brightfield images of microbeads generated at varying dispersed (Qd) and continuous (Qc) phase flow rates at different surfactant wt% (i: 1wt%, ii: 5 wt%, iii: 10wt%) Scale bar is equal to 750 $\mu m$ **B)** Large bead generated with flow rates Qd= 20 $\mu L/min$ and Qc= 250 $\mu L/min$ at 2, 4, and 6 % alginate. Scale bar is equal to 750 $\mu m$. **C)** Coefficient of variation of microbeads fabricated at different flow rates and surfactant wt%. **D)** Microbead size correlation for small, medium and large beads (**i, ii, iii** respectively) for beads fabricated at increasing seeded cell densities (N=20) (one-way ANOVA, ns= non-significant).

#### S3. Encapsulated Cell Viability

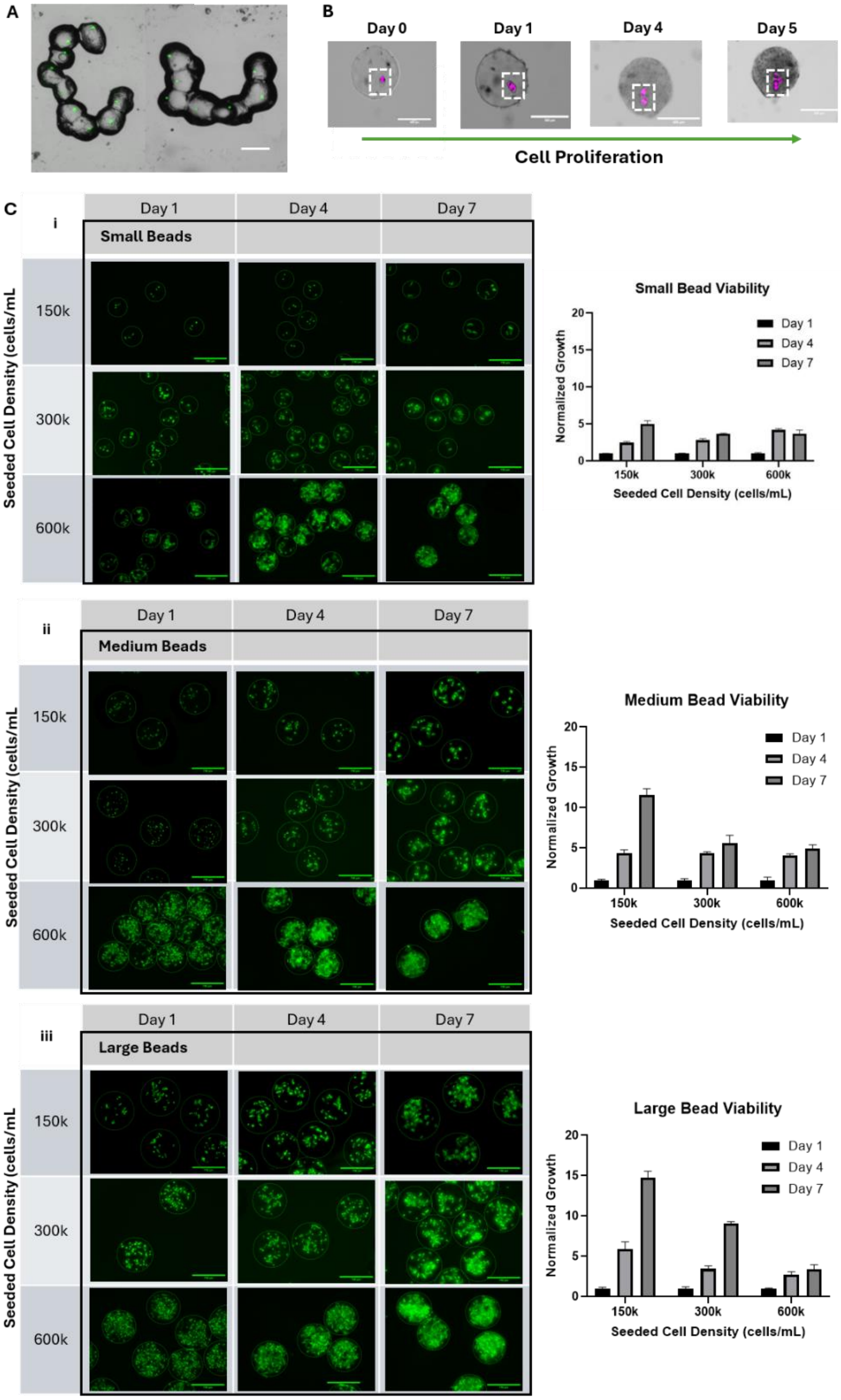



***Figure S3.*** **A)** Brightfield and fluorescent microscopy images of single cell beads assembled in “dry” state on microscope slide. *Scale bar is equal to 750 $\mu m$* **B)** Brightfield and fluorescent microscopy images isolated single cell proliferating over 5 days. *Scale bar is equal to* 350 $\mu m$ **C)** Fluorescent microscopy Cy5 signal showing cell chlorophyll autofluorescence of small, medium, and large beads (**i**, **ii**, and **iii** respectively) at different seeded cell densities increasing over 7 days. *Scale bar is equal to 750 $\mu m$* Quantitative MTS viability data is displayed in the graphs to the right of the images.

### S4. Bioluminescent Characterization

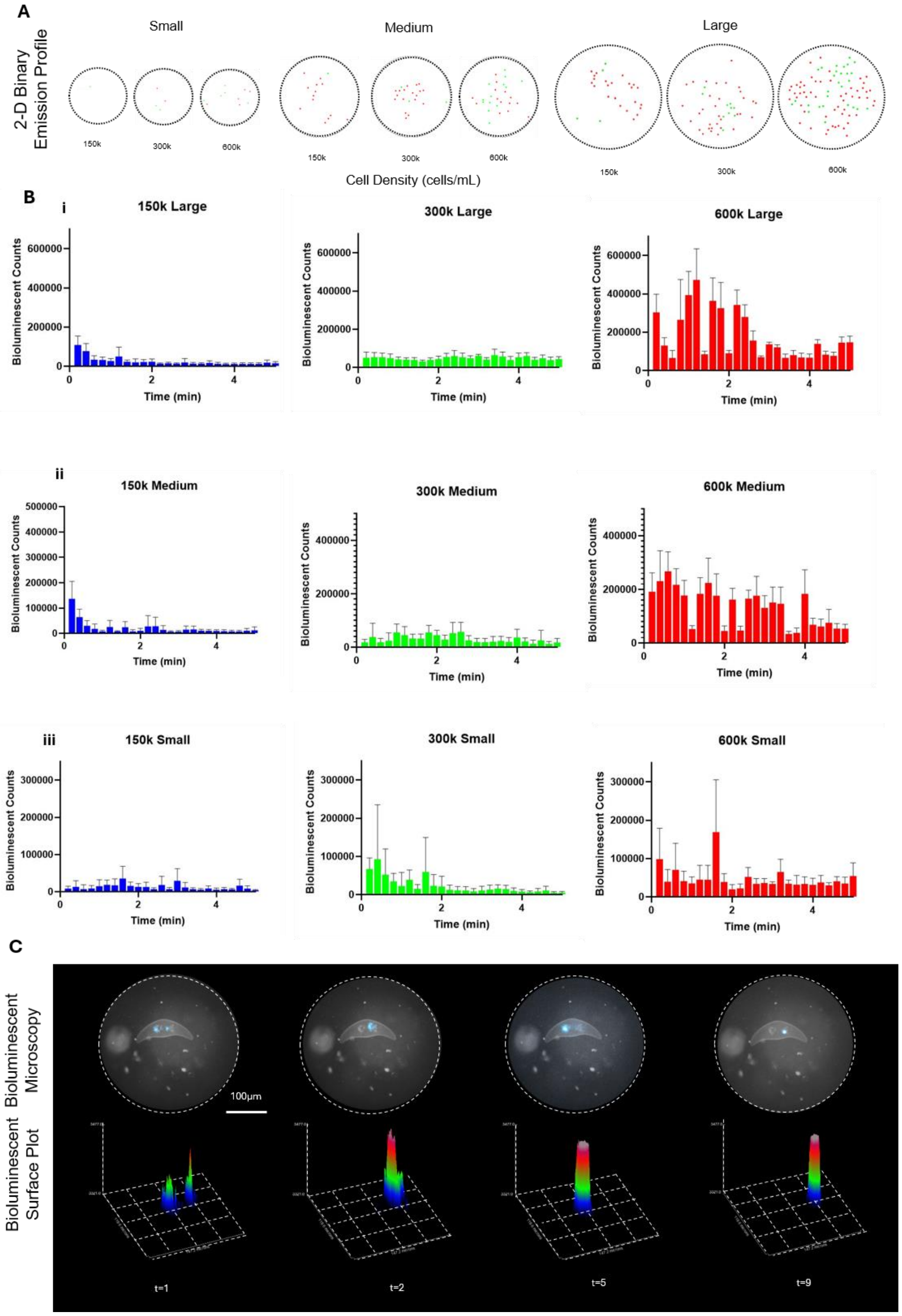


**Figure S4. A)** 2-D binary emission map of each bead displayed in Fig. 2A. Generated via multiplexing Cy5 and bioluminescent signal. **B)** Bioluminescent counts over 5 min via IVIS of 10 beads of each type, i. Small ii. Medium iii. Large at 150k 300k and 600k cells/mL. **C)** Bioluminescent signal from single encapsulated overlayed DAPI stained cell shell at time points t= 1, 2, 5, and 9 seconds. Corresponding bioluminescent surface emission plot displayed below each image.

#### S5. Composite granular ink 3-D Printing

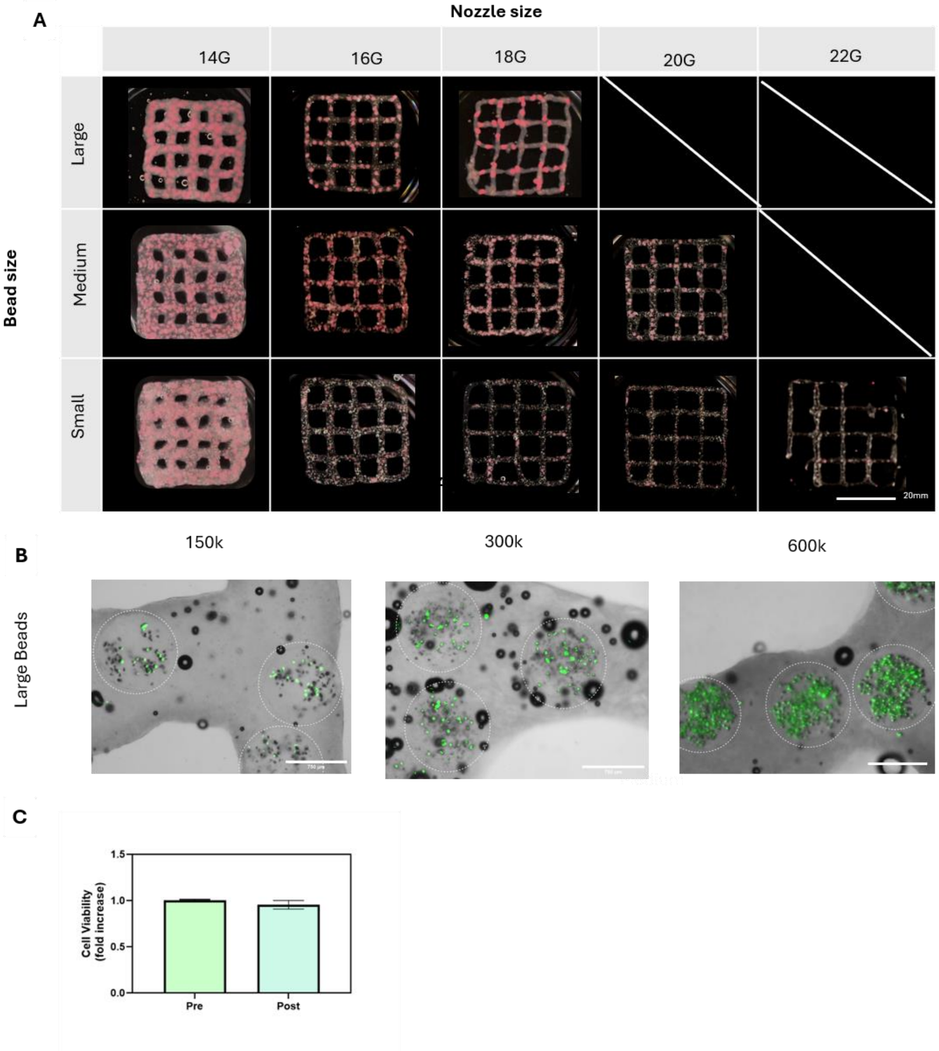



**Figure S5.A)** 3-D printing nozzle size optimization for granular inks comprised of large, medium or small beads. Scale bar is 20mm. **B)** Brightfield and fluorescent Cy5 imaging showing 3-D printed constructs with large beads at 150k, 300k and 600k cell/mL in phase 1. Scale bar is 750 µm. **C)** MTS metabolic assay data on pre and post printed cell laden large beads at 300k cell/mL (N=3).

### S6. Jammed Tube

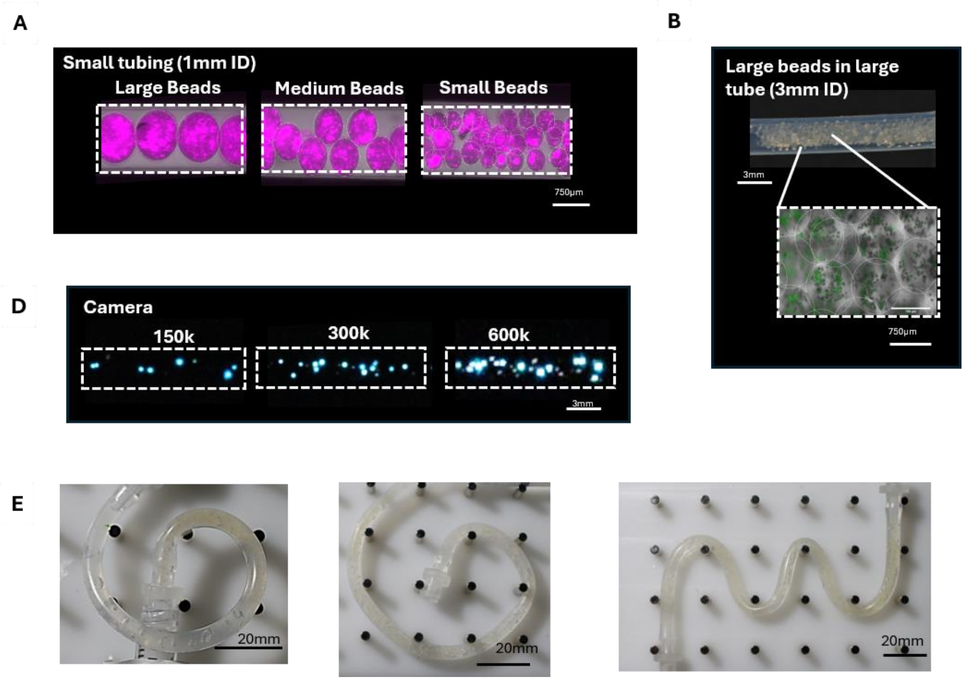


**Figure S6**. **A)** Brightfield and fluorescently tagged large, medium and small alginate beads jammed into 1mm ID silicon tubing. Scale bar is 750 µm **B)** Camera image above brightfield (Scale bar is 3mm) and fluorescent Cy5 microscope image of 300k cells/mL large beads jammed int 3mm ID silicon tubing (Scale bar is 750 µm). **C)** Superimposed camera images of chemically stimulated jammed constructs in 1 ID silicon tubing with large beads at 150k, 300k and 600k cells/mL. (Scale bar is 3mm) **D)** Camera images of configured graded larger jammed constructs shown in Fig. 4G (Scale bar is 20mm)
